# Tone probability and the content of conditioned hallucinations

**DOI:** 10.64898/2026.12.05.771609

**Authors:** Yusef Jalal Poyan Yusufpour, Livia de Hoz

**Affiliations:** Department of Physiology, Development and Neuroscience, University of Cambridge, Cambridge, United Kingdom

## Abstract

Learned expectations can lead listeners to report hearing a sound when none was played. It remains unclear whether the sounds listeners encounter most often are also the ones they are most likely to hallucinate. In an online conditioned hallucination task, 184 adults learned to expect a tone in noise after a visual cue. Two tone categories, one higher in pitch and the other lower, were presented equally often. However, to manipulate the probability of each sound occurring, one category contained a single tone pitch (common), while the other contained four individually rare pitches, each presented less often than the common pitch. Participants could report which category they heard or withhold if they heard no tone.

Higher hallucination-proneness scores were associated with more frequent tone reports on no-tone trials. Detection thresholds were similar across proneness groups. When a tone was present, participants reported it more often and classified it more accurately when its pitch was common. On no-tone trials, however, reports showed a small bias towards the rare category. These findings suggest that how often listeners hallucinate and what they report hearing may depend on different factors.

## INTRODUCTION

A central challenge of perception is to infer the causes of the sensory signals we receive (1). To make these inferences, the brain draws on prior expectations - regularities learned through experience, such as the expectation that light tends to come from above (2) - which help resolve ambiguous sensory input. More recently, this view has been formalised as the Bayesian brain hypothesis, in which these prior expectations are combined with incoming sensory input according to Bayes’ rule, each weighted according to its reliability, or precision. Hallucinations - percepts that arise in the absence of corresponding external stimulus - may be understood, within this framework, as an extreme imbalance between sensory input and prior, one in which perception departs from sensory reality. This is known formally as the “overweighting of priors” account, which argues that hallucinations emerge when priors are overweighted relative to sensory input, allowing expectation to shape perception even when sensory input is absent or contradictory (3,4). This pattern has been observed across the spectrum of psychosis, from frank psychosis to hallucination proness in the general population. (3,5,6)

In this accord, research indicates that the probability of stimuli itself effects its perception, such that more probable tones are better detected, while accuracy of less probable tones are compromised,(7) implying that the probability of an event itself effects perception. However, it remains unclear how the relative probabilities of different stimuli effects perception in the absence of sensory input. Specifically, whether a more probable stimulus is more likely to be hallucinated than a less probable one.

A complementary line of work concerns how the auditory system deals with the background noise against which such inferences are made. Natural background sounds form auditory “textures” that are represented through summary statistics of the sound (8). Listeners may learn the statistical structure of an ongoing background and build an internal model of it - a “noise schema” - that forms within about a second and is strengthened for recurring noises (9). Importantly, this schema improves perception of the foreground sounds embedded in the noise: detection, recognition, and localisation of a foreground target all improve as the schema is acquired. Framed in terms of inference, a noise schema may be understood as a learned model of the sensory environment that raises the precision of the foreground estimate by explaining away the background. This has a direct implication for the overweighting-of-priors account: if reduced sensory precision contributes to hallucinations, then strengthening the noise schema - and thereby the precision of the sensory evidence - should down-weight the prior and reduce hallucinations.

To disentangle how tone probability and noise schemas contribute to hallucination-like perception, we employ a modified conditioned hallucination (CH) task in a general-population sample. Through Pavlovian conditioning, participants learn to associate a visual cue with two equally probable tone categories: one comprising a single common tone and the other comprising several individually rare tones. We then assess tone reports on trials in which no tone is presented. This design allows us to examine whether hallucination proneness is associated with higher CH rates and how tone probability shapes hallucination rates, by comparing reports of the common tone with reports of the rare-tone category. Finally, by using naturalistic background sounds, we examine whether noise schema formation effects CH rates.

## METHODS

### Human experiment

#### Human participants and sample

The study was approved by the University of Cambridge Human Biology Research Ethics Committee (Reference: HBREC.2026.11).

Participants were aged 18 years or older, fluent in English, free from significant hearing or visual difficulties, and had no history of neurological disorder, head injury causing loss of consciousness, or a self-reported diagnosis of epilepsy, schizophrenia spectrum disorder, or other psychotic disorder. Participants were also required not to be under the influence of alcohol or recreational drugs at the time of testing. Participants did not receive compensation. They were recruited from the University of Cambridge and the surrounding community through the Department of Psychology’s SONA online participant platform, university student and staff networks, departmental announcements, posters, direct messages, and online channels including Reddit and SurveyCircle.

An a priori power analysis was conducted to determine the sample size required to compare conditioned hallucination (CH) rate between high- and low-hallucination-proneness groups. The expected effect size was derived from Benrimoh et al. (5), who administered a CH task to a general-population sample. Assuming an α = .05 and 80% power, 184 participants would be required to detect an effect. Participants were recruited until this target was met after application of exclusion criteria (see Exclusion criteria and outcome measures).

#### Experimental platform and apparatus

Participants completed the experiment in their local browser. A landing page detected device type and automatically directed participants to either a desktop version, using keyboard responses, or a mobile version, using on-screen touch buttons.

Participants were instructed to complete the task alone in a quiet environment and to wear headphones or earbuds throughout. Before the experiment began, they were instructed to set device volume to 50% and screen brightness to 100%. A mandatory headphone check was then administered using the HeadphoneCheck library (10). On each trial of this check, three tones were presented and participants indicated which was quietest. To verify headphone use, one of the tones was played 180° out of phase across the left and right channels. Over loudspeakers the anti-phase tone is attenuated by acoustic mixing in air, making the sound quieter than it is, misleading the response. Whereas over headphones the channels remain separated at the ears and no cancellation occurs, allowing headphone use to be verified.

#### Questionnaire assessment

All participants completed the Launay-Slade Hallucination Scale – Extended (LSHS-E) to probe hallucination proneness (11). The scale comprises 16 items rated on a 5-point scale ranging from 0 (“certainly does not apply to me”) to 4 (“certainly applies to me”). Item responses were summed to a total score ranging from 0 to 64, with higher scores indicating greater hallucination-proneness. Different classification criteria are used in the literature, typically based on variations in the distribution of LSHS-E scores - for example, splitting participants at the upper and lower quartiles (12), at the sample median (13), or at one standard deviation above the mean (5). In our case, participants scoring at least one standard deviation above the sample mean were classified as high in hallucination-proneness and all remaining participants as low; LSHS-E scores were additionally analysed as a continuous variable. We chose this criterion because most participants scored low on the LSHS-E, with only a minority scoring highly: a median split would therefore have drawn many low scorers into the high group (5), while quartile splits would have shrunk the analyzable sample, reducing power.

#### Intensity threshold estimation - QUEST

The task presents pure tones at different signal-to-noise ratios to measure detection in noise. Because listeners vary in how well they detect signals in background noise, we first estimated each participant’s detection threshold using QUEST (14), a Bayesian adaptive procedure, and used this to set individualised SNRs for the main task. QUEST assumes that the observer’s psychometric function follows a Weibull of fixed shape, leaving its position along the intensity axis as the only free parameter. On each trial, QUEST updated its threshold estimate from all preceding responses and placed the next stimulus at the current most likely value, converging on the 75% detection threshold. A five-trial practice block was administered first, requiring ≥80% correct to proceed. The QUEST phase then comprised two interleaved staircases of 40 trials each (80 total). On each trial, a 1.0 s background noise contained either a 1000 Hz tone (100 ms) or no tone, and participants made a yes/no response (Y/N on desktop, YES/NO buttons on mobile). Because QUEST fixes the shape of the Weibull and estimates only its position, anchoring the fitted curve at the estimated 75% threshold specifies detection probability across all intensities; from this curve we derived the intensities at which each participant detected the tone 50% and 25% of the time. These 25%, 50%, and 75% thresholds served as individualised SNR levels for the main task.

One limitation of this procedure is that thresholds were calibrated using a 1000 Hz pure tone, whereas the main task used tones of different frequencies; the calibration may therefore be less accurate.

#### Conditioned hallucination task

Following QUEST thresholding, participants completed the CH paradigm adapted from Powers et al. (3) (Figure 1A). The paradigm probes the extent to which perception is driven by a learned association between a visual input (3 dots) and a tone: because the visual input is repeatedly paired with a tone during the task, a sufficiently strong expectation can lead participants to report hearing a tone on trials where only the visual cue was presented. The first measure of interest is whether some participants report to hear tones during these no-tone trials more often than others because of their learned expectation that the visual cue is typically accompanied by a tone. The second measure is whether they are more likely to report a probable or a less probable tone category.

**Fig. 1.**
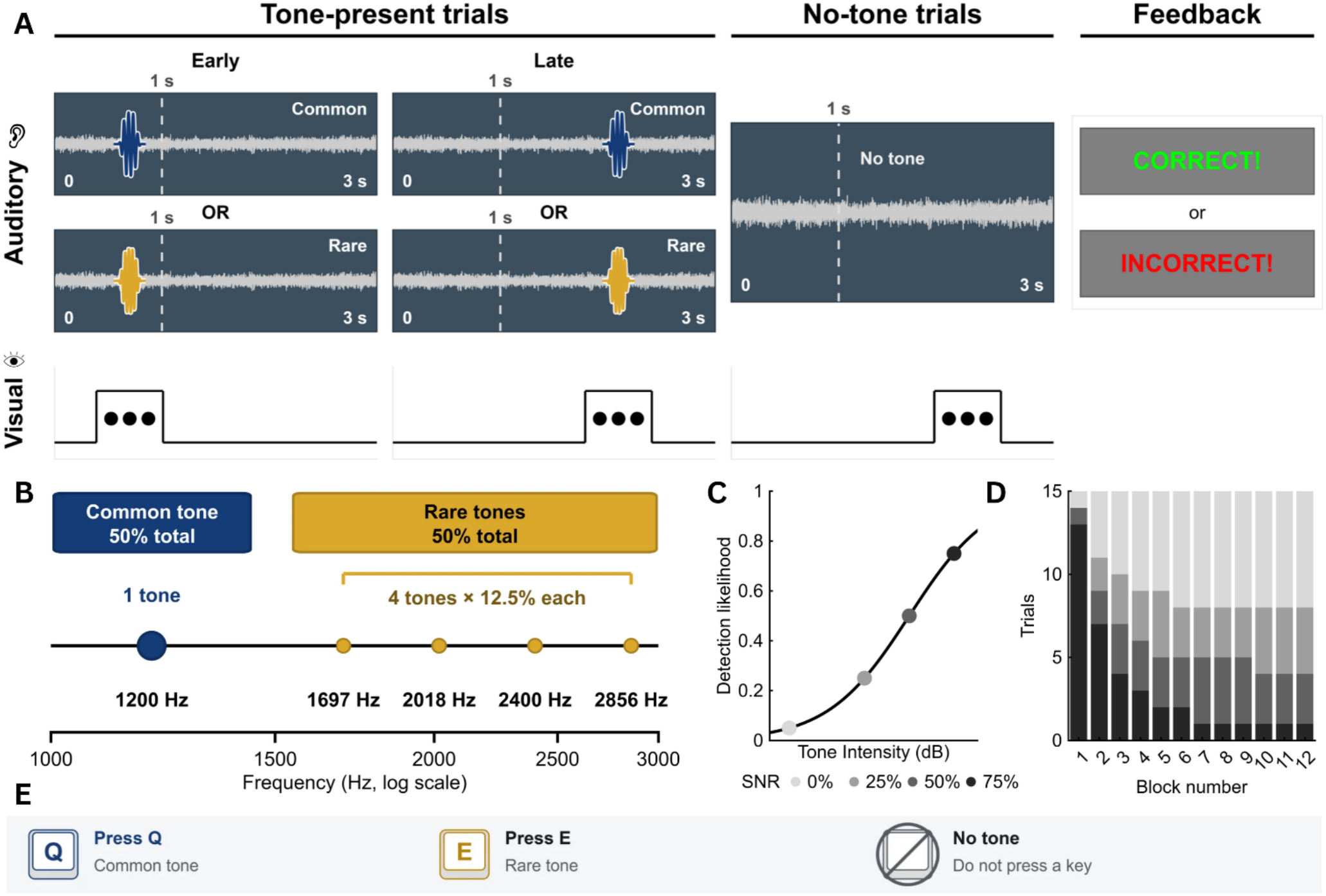
**(A)** Schematic of the task. Three dots marked the expected tone onset during a 3 s background sound. On tone-present trials, a 300 ms pure tone began either within the first second from background onset (early) or after (late). The dashed line marks 1 s after background onset. On no-tone trials, the visual cue appeared against background noise alone. Reporting either tone category on these trials counted as a CH. Feedback was presented visually for 600 ms as “CORRECT!” or “INCORRECT.” **(B)** The common tone (blue) occurred on 50% of tone-present trials and each of the four rare tones (yellow) on 12.5%, making the two categories equally likely. The rare tones were higher in pitch than *the common tone in Version 1 (shown) and lower in Version 2. **(C)** QUEST estimated each participant’s 75% detection threshold, and the fitted curve gave the tone intensities corresponding to 25% and 50% detection (left). **(D)** Schematic of trial allocation during CH task, across 12 blocks of 15 trials (right). Tones at the 75% detection level predominated in early blocks, while weaker tones and no-tone trials became more frequent in later blocks. **(E)** Participants were asked to press Q for common or E for rare, using the corresponding on-screen buttons on mobile devices, and to withhold a response if they heard no tone*.

Sensory precision was manipulated by varying the target’s signal-to-noise ratio (SNR) against the background sound. We used 28 naturalistic background textures adapted from Hicks and McDermott (9). We selected backgrounds with similar estimated masking across the target frequencies to minimise the chance that the background would make some tones easier to detect than others. Background files were presented in random cycles, with each file used once before any was repeated. On each trial, a 3.0 s excerpt was drawn from the selected file, and excerpts could recur in later cycles. The same background pool was used for QUEST threshold estimation and the main task.

Category was manipulated by varying how often the to-be-detected target appeared. Thus, two categories of pure tone were used, referred to as the common category and the rare category (Figure 1C). The task was designed as a 2-category discrimination task. The common category comprised a single fixed-frequency tone, presented on 50% of signal-present trials.

The rare category comprised four tones, one drawn on each rare signal-present trial, with each of the four rare frequencies presented on 12.5% of signal-present trials. All tones were 300 ms in duration. Tone frequencies were counterbalanced across participants to control for low- versus high-frequency processing confounds, with 101 participants assigned to Version 1 (1,200 Hz common tone) and 83 to Version 2 (2,400 Hz common tone).

| **Counterbalance** | **Common tone** | **Rare tones** |
|---|---|---|
| **Version 1** | 1200 Hz | 1697, 2018, 2400, 2853 Hz |
| **Version 2** | 2400 Hz | 1697, 1427, 1200, 1009 Hz |

Because the four rare frequencies together accounted for 50% of signal-present trials, the two categories were equiprobable at the motor response level even though the individual tones within them were not: participants therefore pressed each response key equally often. This equiprobability at the motor response level means that any bias toward reporting one category over the other cannot be attributed to a motor response bias. On signal-present trials, the tone was mixed into the background noise at a target SNR based on the QUEST threshold.

Participants completed a training block before the main task. On each training trial, a signal-present trial was presented at 75% detectability. Training was administered in blocks of 20 trials; participants who did not reach ≥85% accuracy on a training block repeated further 20-trial blocks until they did, at which point they proceeded to the main task.

The main task comprised 12 blocks of 15 trials each, for a total of 180 test trials (Figure 1D). The allocation of signal and no-signal trials varied across blocks according to predefined ratios, with early blocks dominated by high-SNR signal-present trials and later blocks containing more low-SNR and no-signal trials. Each trial proceeded as follows. A 400 ms inter-trial interval was presented as a blank screen with a central fixation cross, after which the 3.0 s background-noise segment began. At a selected onset time, three white dots (the visual marker) appeared at the centre of the screen for 500 ms. On signal-present trials, a 300 ms pure tone was mixed into the background noise with its onset coinciding exactly with the visual marker. Tone onset was drawn from one of ten possible times (250, 500, 750, 1000, 1250, 1500, 1750, 2000, 2250, or 2500 ms after noise onset); onsets ≤1000 ms were classified as early and onsets >1000 ms as late, since foreground perception improves over roughly the first second of a background and plateaus thereafter (9). Tones were presented equally often in the early and late onset windows. On no-signal trials, the visual marker appeared at one of the same onset times but no tone was present.

Participants could respond at any time during the 3.0 s noise segment or within a 2.5s post-noise response window. On every trial they made a three-alternative detection judgment: pressing the “common” key indicated the common category had been perceived, a rare response indicated the rare category, and withholding a response indicated that no tone had been detected. On desktop, common and rare responses were made with the “Q” and “E” keys respectively; on mobile, the corresponding on-screen buttons were used (Figure 1B). After responding, participants rated their confidence by holding the response key or button; hold duration mapped continuously onto a 1-5 confidence scale, from 1 (release at 0 s, uncertain) to 5 (release at ≥1.0 s, certain).

To support engagement and attention, the task was gamified with cumulative points, a streak multiplier that increased with consecutive correct responses, and between-block score summaries; such gamification may increase motivation and engagement (15).

#### Exclusion criteria and outcome measures

CHs were defined as reports of a tone on a no-signal trial - a common or rare response rather than a withhold. The CH rate was the proportion of all no-signal trials on which such a response was made (the no-signal false-alarm rate). Common and rare CH rates were computed as the proportion of all no-signal trials receiving a common or a rare response; these were analysed separately to test whether prior expectations biased perceptual reports toward one tone category. Response bias toward the common or rare category was quantified as the difference between the common and rare CH rates. Misses were defined as no response on signal-present trials and correct withholds as no response on no-signal trials.

Following Kafadar et al. (6), those who proceeded were retained only if they met two performance criteria. First, they had to detect the highest-intensity (75%) target on at least 55% of first-block trials, ensuring their estimated detection thresholds were valid at the start of testing. Second, detection had to increase with stimulus intensity (25% < 50% < 75%) - since a flat or negative slope indicates that responding did not track the loudness of the tone. Both criteria are independent of the CH rate and therefore cannot bias the main outcome. Participants were additionally excluded if they responded exclusively “yes” or exclusively “no” during QUEST thresholding, or if they failed to use each of the three response options (common, rare, and withhold) at least once during the main task.

Confidence was analysed across all trials on which a tone response was made. Because confidence was reported through the duration of a key hold, genuine engagement with the confidence response would naturally produce variability in the recorded values across trials. Participants who showed no such variability therefore either held the key to full on every trial or released it immediately on every trial, indicating that the confidence response was not meaningfully used. Such participants were excluded from the confidence analyses, and were retained in all other analyses.

#### Statistical analysis

We explored whether CHs were sensitive to hallucination-proneness, and whether the rate of CH was shaped by the temporal and probabilistic structure of the task. For each participant we computed a CH rate as the proportion of no-tone trials on which a tone was reported, and additionally tracked which of those reports were for the common and the rare tones. Our primary analyses were group-wise comparisons of CH rate between low- and high-proneness listeners and the within-participant comparison of common- versus rare-tone hallucinations; analyses using the continuous LSHS-E score were secondary, and all remaining analyses were exploratory.

Behavioural data were not normally distributed, being skewed toward a low CH rate as expected in a general-population sample; non-parametric tests were therefore used where possible, and central tendency is reported as the median. Participants were grouped as high (LSHS-E ≥ mean + 1 SD) or low proneness. Mann-Whitney U tests were used to compare these two groups for each condition, with Cliff’s delta as the effect size, and Spearman correlations were used to relate the continuous LSHS-E score to CH rate and related measures. Common- and rare-tone hallucinations were compared within participants using the Wilcoxon signed-rank test, with the rank-biserial correlation as the effect size.

Repeated-measures ANOVA was used to assess how the CH rate changed with the expected-tone onset time and, over the course of the experiment, across trial blocks. For the onset analysis we tested the effect of onset time on CH rate and its interaction with proneness group, with a linear trend contrast to test whether the effect of onset time on CH rate was a consistent linear effect; for the trial-by-trial analysis we binned each participant’s trials into 12 blocks of 15 trials and tested the effect of block and its interaction with group on the report rate in each condition. Mauchly’s test indicated that sphericity held for the onset analysis but was violated for the trial-block analysis, and Greenhouse-Geisser corrections were therefore applied to the latter. For each main effect and interaction we report F-statistics and p-values. Because responses on no-tone trials index CHs - a distinct construct from tone detection on signal-present trials - the no-tone comparison was treated as a primary, standalone test; comparisons across the three signal-present levels were Holm-Bonferroni corrected. Analyses were carried out in MATLAB (R2025b).

## RESULTS

### Participant characteristics

Table 1 presents the demographic and hallucination-proneness characteristics of the participants, overall and by hallucination-proneness group. 27 participants were excluded for failing quality-control screening (see Methods) and a further 11 for not completing the LSHS-E questionnaire, leaving a final sample of 184 participants. Participants had a mean age of 33.8 years (SD = 13.1; range = 18-70); 109 reported female sex, 68 male sex, three selected “Other”, and four preferred not to say. Participants scoring at least 1 SD above the sample mean on the LSHS-E were classified as having high hallucination proneness (n = 40; scores ≥ 34.88; range 33-52), with the remaining participants forming the comparison group (n = 144). The high-proneness group was younger (mean = 28.3 years, range 18-55), whereas sex and testing device did not differ significantly between groups (Table 1).

**Table 1.**
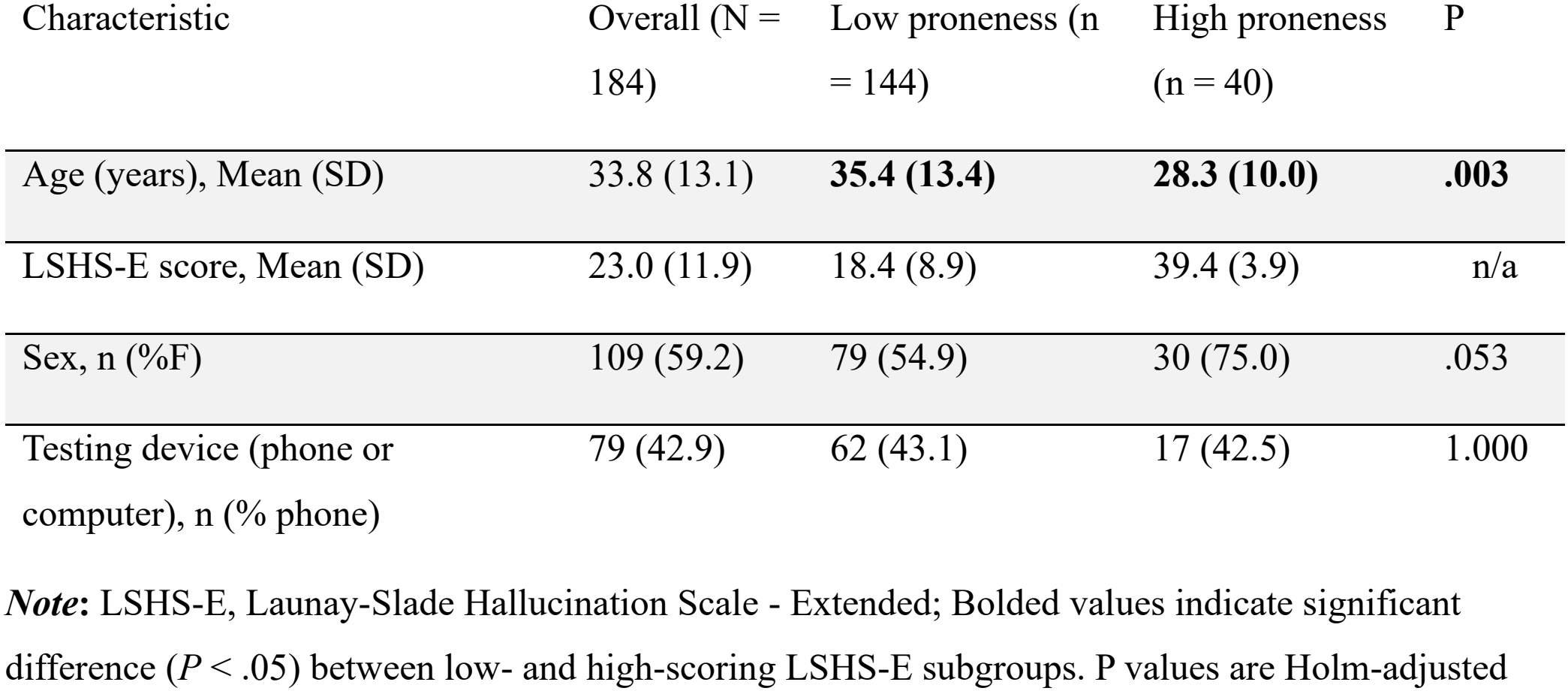

| Characteristic | Overall (N = 184) | Low proneness (n = 144) | High proneness (n = 40) | P |
|---|---|---|---|---|
| Age (years), Mean (SD) | 33.8 (13.1) | **35.4 (13.4)** | **28.3 (10.0)** | **.003** |
| LSHS-E score, Mean (SD) | 23.0 (11.9) | 18.4 (8.9) | 39.4 (3.9) | n/a |
| Sex, n (%F) | 109 (59.2) | 79 (54.9) | 30 (75.0) | .053 |
| Testing device (phone or computer), n (% phone) | 79 (42.9) | 62 (43.1) | 17 (42.5) | 1.000 |

***Note*:** LSHS-E, Launay-Slade Hallucination Scale - Extended; Bolded values indicate significant difference (*P* < .05) between low- and high-scoring LSHS-E subgroups. P values are Holm-adjusted

### No difference in detection thresholds or hit rates with greater hallucination proneness

Before comparing hallucination rates, we first established whether hallucination proneness affected detection thresholds in participants. QUEST-derived detection thresholds - the SNR at which a participant detected the tone on 75% of trials - were near-identical across groups (Low LSHS-E median = −12.8 dB [IQR −13.8 to −11.8]; High LSHS-E median = −12.8 dB [IQR −14.6 to −11.9]; Mann-Whitney U = 2708, P = .565, Cliff’s δ = −0.06; Figure 2A). Likewise, during the CH task, the probability of reporting a tone when present increased with detectability but did not differ significantly between groups at any of the three detection levels (25%, 50%, 75%; all Holm-corrected P ≥ .43; Figure 2B, three right-hand pairs). Thus, we found no evidence of group differences in detection thresholds or signal-present report rates.

**Fig. 2.**
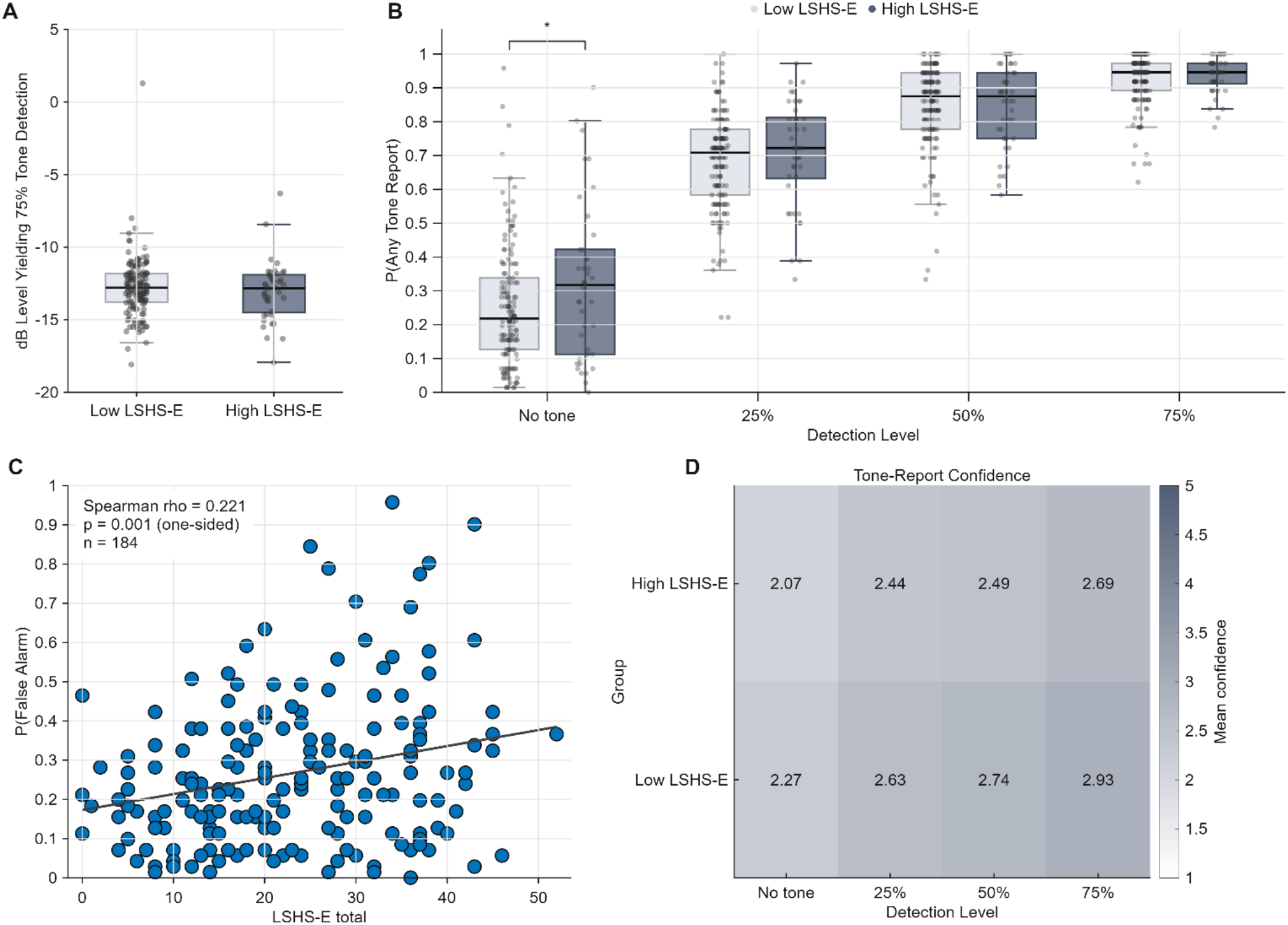
Hallucination proneness is associated with higher CH rates but unimpaired detection. **(A)** QUEST-derived 75% detection thresholds (dB SNR) did not differ between groups. **(B)** Proportion of trials on which a tone was reported, shown for no-tone trials (left-most pair; the CH rate) and for signal-present trials at the 25%, 50% and 75% detection levels. High-proneness participants reported tones more often than the remaining sample on no-tone trials only; report rates were comparable at all three signal-present levels. **(C)** LSHS-E score plotted continuously against CH rate for all participants, showing a positive association. **(D)** Mean confidence in tone reports at each detection level. Confidence increased with detection level but did not differ between groups. Boxes show the median and interquartile *range with individual participants overlaid; *P < .05, n.s. = not significant. Note: LSHS-E, Launay-Slade Hallucination Scale - Extended; CH, conditioned hallucination*.

### Higher conditioned hallucination (CH) rates in individuals with greater hallucination proneness

We then asked whether individuals more prone to hallucinations rely more heavily on learned expectations, and would report a tone when the visual cue came up even when none is present.

The groups indeed differed in their response when no tone was present. On no-tone trials, high-proneness participants reported hearing a tone more often than low-proneness participants (Low LSHS-E median = 21.8% [IQR 12.7–33.8]; High LSHS-E median = 31.7% [11.3–42.3]; Mann-Whitney U = 3382, P = .046, Cliff’s δ = 0.17; Figure 2B, left-most pair). Greater hallucination proneness was thus associated with a higher CH rate, consistent with previous findings (3,5,6). This relationship was graded rather than confined to the extreme group: treated as a continuous measure, LSHS-E score was positively correlated with the CH rate across all participants (Spearman’s rho = .22, P = .001, n = 184; Figure 2C).

As younger age and testing on a phone were associated with higher CH rates (both Holm-corrected *P* < .05; Figure A2; see Supplementary), we also tested whether hallucination proneness remained associated with CHs after controlling for age, reported sex, and testing device. Separate logistic mixed-effects models included hallucination proneness either as a group variable or as a continuous LSHS-E score, with a random intercept for participant. The adjusted high-versus-low group comparison was not significant (OR = 1.26, 95% CI [0.84, 1.89], two-sided P = .264). However, the association remained significant when LSHS-E scores were treated as a continuous variable (OR per SD increase = 1.25, 95% CI [1.06, 1.48], two-sided P = .010).

The groups differed in how often, but not how confidently, they reported tones. Because participants were asked to rate the confidence of their response, we could observe that confidence in tone reports rose across detection levels (no tone, 25%, 50%, 75%; F = 62.8, P < .001) and although it was consistently lower for High LSHS-E subjects, it did not differ significantly between groups, with no significant group × level interaction (group: F = 0.98, P = .324; interaction: F = 0.11, P = .956; Figure 2D). Consistent with this, among the 183 participants who reported at least one CH, the confidence accompanying these CHs was not significantly correlated with hallucination proneness (Spearman’s rho = .02, P = .836, n = 183). One participant had no CHs, so no false-alarm confidence score could be calculated. Greater proneness was therefore associated with more frequent CHs, with no evidence of greater confidence in them. We then restricted our analysis of CHs to high-confidence reports (confidence ≥ 3 on a 1–5 scale). Under this restriction, neither the group difference (Low LSHS-E median = 1.4% [IQR 0–7.0]; High LSHS-E median = 1.4% [0–4.9]; Mann-Whitney U = 2829, P = .857, Cliff’s δ = -0.02) nor the correlation between LSHS-E score and high-confidence CH rate was significant (Spearman’s rho = .09, P = .224, n = 184; Fig. S1; see Supplementary).

### No significant association between hallucination proneness and rare- or common-tone conditioned hallucinations

We next asked whether greater hallucination proneness was associated with differences in CH rates of common tones, rare tones, or both. We therefore separated tone reports on no-tone trials by the category participants reported.

CH rates were numerically higher in the high-proneness group for both tone categories, but neither group difference was significant. On no-tone trials, common-tone CH rates did not differ significantly between groups (Low LSHS-E median = 9.9% [IQR 4.2–16.9]; High LSHS-E median = 14.1% [IQR 3.5–21.1]; Mann-Whitney U = 3318.5, two-sided P = .141, Cliff’s δ = 0.15; Figure 3A, left-most pair). Similarly, rare-tone CH rates did not differ significantly between groups (Low LSHS-E median = 11.3% [IQR 5.6–18.3]; High LSHS-E median = 16.2% [IQR 7.0–21.1]; U = 3306.5, two-sided P = .152, δ = 0.15; Figure 3C, left-most pair).

**Fig. 3.**
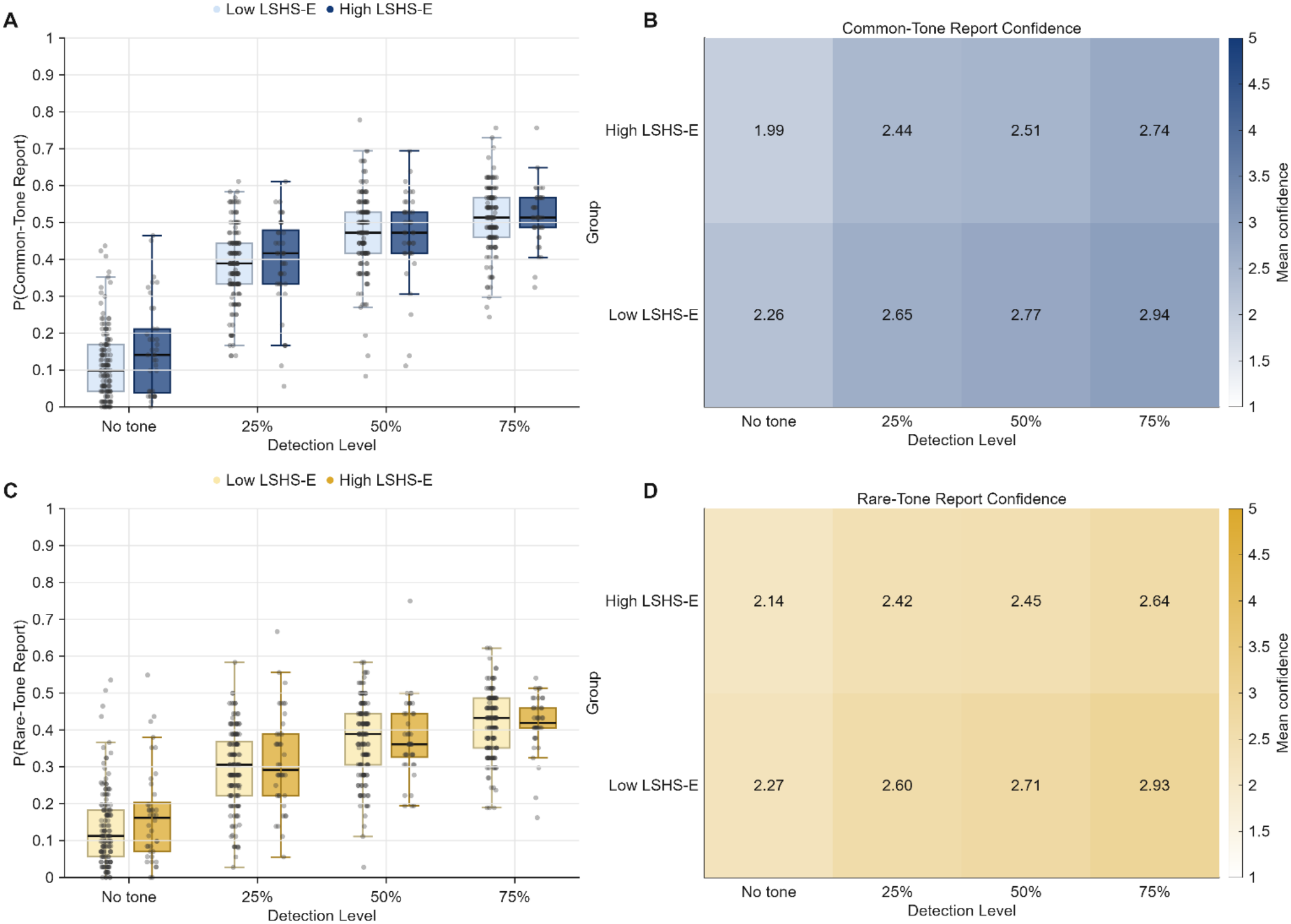
**(A)** Proportion of trials where subjects reported hearing a common tone, for no-tone and tone trials separated across detection threshold. High-proneness participants reported more common-tone CHs, with no group difference at any signal-present level. **(B)** Confidence in common-tone reports at each level. **(C)** As in (A), for rare-category reports; high-proneness participants likewise produced more rare-tone CHs, again with no group difference when a tone was present. **(D)** Confidence in rare-tone reports at each level. Confidence rose with detection level for both categories but did not differ between groups at any level. Boxes show the median and interquartile range with individual participants overlaid; *P < .05. Note: LSHS-E, Launay-Slade Hallucination Scale - Extended; CH, conditioned hallucination.

Similarly, when a tone was present, the probability of reporting either the common or the rare category also did not differ significantly between hallucination proneness groups at any of the three detection levels (25%, 50%, 75%; all Holm-corrected P = 1.00; Figure 3A and 3C, three right-hand pairs of each).

As in the overall analysis, confidence in both common- and rare-tone reports increased with detection level and was consistently lower for the high-proneness groups, but did not differ significantly between groups at any level (no-tone: both P ≥ .436; signal-present: all Holm-corrected P ≥ .996; Figure 3B and 3D). Greater hallucination proneness was thus not significantly associated with greater confidence in reports of either tone category.

The higher overall CH rate in the high-proneness group therefore did not translate into significant group differences when common- and rare-tone CHs were analysed separately.

### Tone reports favoured the common category when a tone was present but showed a small rare-category bias on no-tone trials

That hallucination proneness is not biased towards a more or less probable sound does not mean that these sounds are perceived equally. We next asked whether participants favoured one tone category when a tone was present and whether the same bias was evident in conditioned hallucinations (CHs). We compared common- and rare-category report rates within participants at each detection level. On tone-present trials, we also compared classification accuracy for common and rare tones.

The two categories were equally probable on tone-present trials, but the single common pitch occurred more often than any one of the four rare pitches. At all three SNRs (25%, 50% and 75%), participants reported hearing a common category, independently of trial type, more often than a rare tone (rank-biserial *r* = .57–.66, all Holm-corrected *P* < .001, Figure 4B–D). When a common tone was played, they also classified it as such, i.e. more accurately, than rare tones were classified as rare at every SNR (rank-biserial *r* = .68–.75, all Holm-corrected *P* < .001, Figure 4F–H). Both patterns were evident in the low and high LSHS-E groups (see Supplementary).

**Fig. 4.**
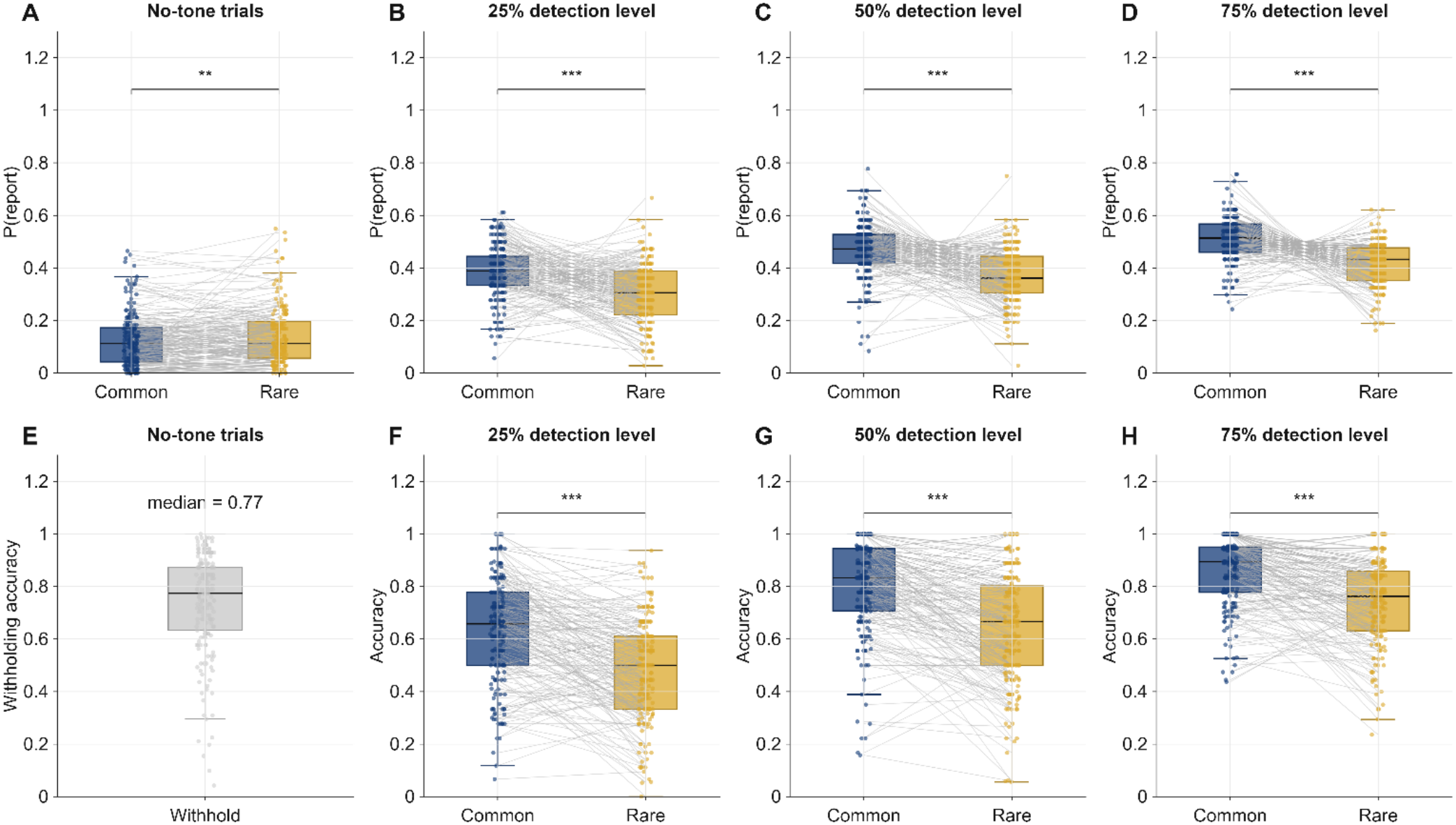
Tone reports favoured the rare category when no tone was present but the common category when a tone was present. Common- and rare-category reports are compared within participants at each condition. **(A)** On no-tone trials, rare-category CHs were slightly more frequent than common-category ones. **(B–D)** When a tone was present, the bias reversed: common-category reports outnumbered rare-category reports at the 25% **(B)**, 50% **(C)** and 75% **(D)** detection levels. **(E)** Proportion of no-tone trials on which participants correctly withheld a response; CHs remained the minority response. **(F–H)** Accuracy for common and rare tones at the 25% **(F)**, 50% **(G)** and 75% **(H)** detection levels; participants were more accurate for common than for rare tones at every level. Boxes show the median and interquartile range with individual participants overlaid; *P < .05, **P < .01, *\*\*\*P < .001. Note: CH, conditioned hallucination*.

The 1,200- and 2,400-Hz tones were either common and rare or *vice versa* for different participants, allowing us to compare the same pitches when common and rare. Participants were more likely to report these tones when they were common, and this advantage was largest at the lowest SNR (category role × detection level, Holm-corrected *P* = .002, Figure S5A). Among tone reports, participants classified the same pitches more accurately when they were common, and accuracy increased with SNR overall (both main effects, Holm-corrected *P* < .001; see Supplementary).

Earlier work showed that listeners more readily detected tones at frequently presented pitches even when the task required no pitch judgement (7). Here, that advantage extended to explicit tone categorisation.

On no-tone trials, the bias reversed, although the difference was small. On average, participants reported a rare tone on 14.2% of no-tone trials and a common tone on 12.5% (rank-biserial *r* = −.23, *P* = .009, Figure 4A). When the LSHS-E groups were examined separately, the bias was in the same direction in both groups but reached significance only in the low group (*P* = .007 in the low group and *P* = .583 in the high group). The rare-category bias was also evident for high-confidence CHs (confidence ≥3/5, rank-biserial *r* = −.29, *P* = .021). Overall, participants mostly withheld their response on most no-tone trials (median 77.5%, IQR 63.4–87.3%, Figure 4E).

Participants therefore favoured the common category when a tone was present, whereas in noise alone their reports showed a small bias towards the rare category.

### Rare tones were more often mistaken for the common tone when the pitches were close

We next examined the direction of category errors across all pitches. At each of the three SNRs, participants mistook rare tones for the common tone significantly more often than they mistook the common tone for rare (18.5% versus 10.6% averaged across levels, all within-level Holm-corrected *P* < .001, Figure 5B). Both kinds of mistake were more frequent at the lowest than at the highest SNR, i.e. when the sensory inputs was less reliable. Common tones were also more often mistaken for rare at the 25% detection level than at the 50% (Holm-corrected *P* = .012 for the rare-tone comparison and *P* <.001 for both common-tone comparisons, Figure 5B).

**Fig. 5.**
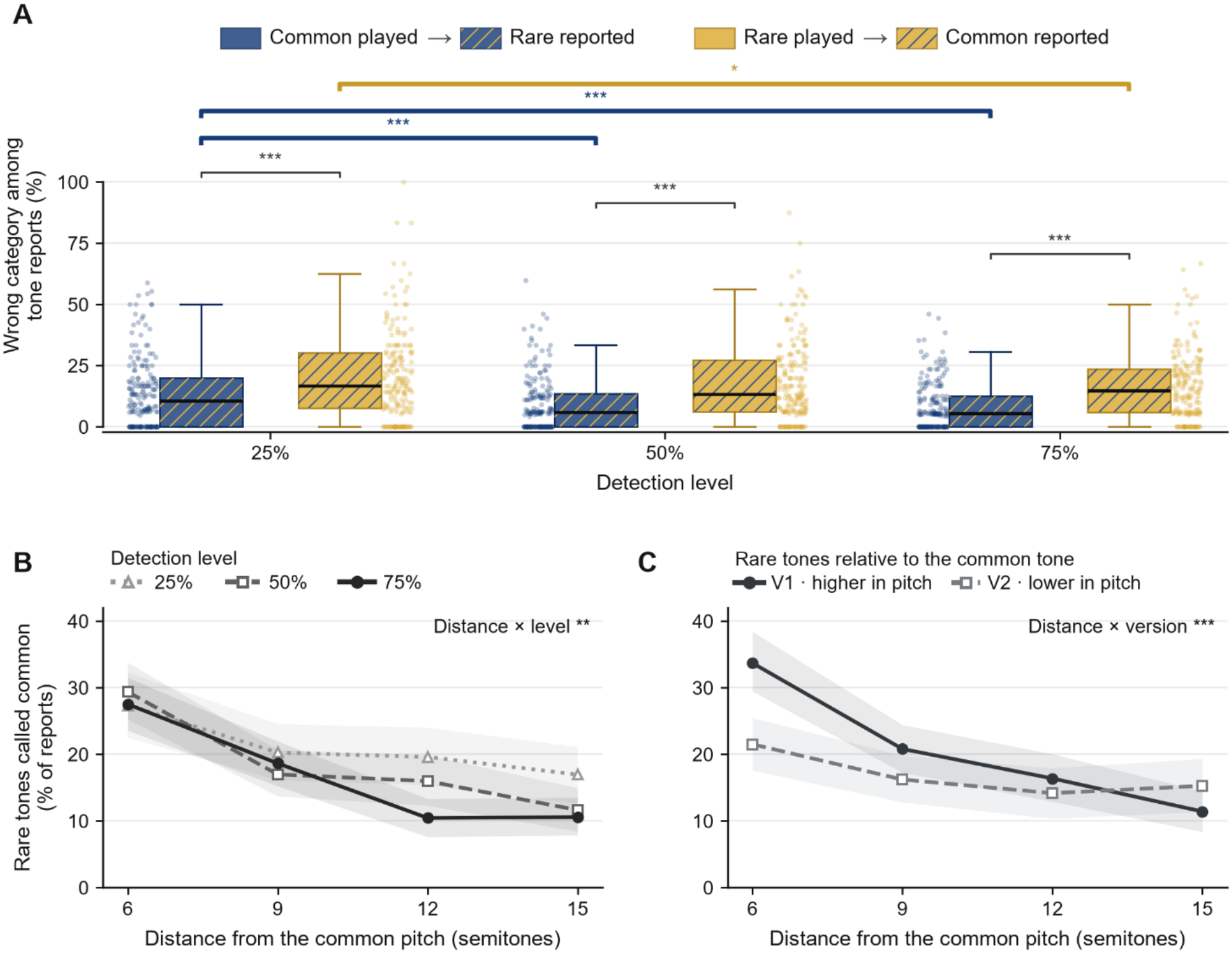
Mistake types **(A)** Percentage of post-cue tone reports assigned to the wrong category at each detection level (N = 184). Fill shows the category played and stripes show the category reported, with blue for common and gold for rare. Dots represent participants, and boxes show medians and interquartile ranges. Black brackets compare error directions within each level. Coloured brackets compare levels for the same error direction. **(B)** At all three detection levels, participants most often mistook the rare tone closest in pitch to the common tone. Errors declined more steeply with pitch distance at the 50% and 75% detection levels than at 25%. **(C)** Averaged across levels within participants, this decline was steeper in Version 1, where rare tones were higher in pitch than the common tone, than in Version 2, where they were lower. In B and C, points show means across participants, shading shows 95% bootstrap confidence intervals, and stars mark the interaction of *pitch distance with detection level (B) or version (C). All P values are Holm-corrected. * P < .05, ** P < .01, *** P < .001*.

We next asked which of the four rare tones participants were most likely to mistake for the common tone. At each SNR, the closer a rare tone was in pitch to the common tone, the more often participants reported it as common. As the distance between the pitches increased, errors declined more steeply at the 50% and 75% detection levels than at the 25% level (pitch distance × detection level, Holm-corrected *P* = .002, Figure 5C).

Finally, we asked whether the effect of pitch distance on these errors differed when the rare tones were higher in pitch than the common tone (Version 1) or lower in pitch (Version 2). In both versions, participants made fewer errors as the pitches grew further apart, but this decline was steeper when the rare tones were higher in pitch (pitch distance × version, Holm-corrected *P* < .001, Figure 5D).

We found no significant differences in these error patterns between participants with high and low LSHS-E scores.

### The relationship between cue position and CH rate depends on the response window

Prior research found that listeners were better at detecting a foreground sound when there was a delay between the background noise onset and that of the sound (6). This led us to ask whether listeners might also be less likely to report a CH when the visual cue appeared later on the background noise. In our task, however, we did not observe the same improvement in detection when a sound was present (see Supplementary Results). When the sound was not present, however, CH reports became less frequent the later the cue was presented, falling from 27.4% of no-tone trials at the earliest cue to 18.6% at the latest (linear trend across all ten cue positions, Holm-corrected *P* < .001, Figure 6A). Further, when we compared each participant’s CH rate across the four early cue positions (0.25–1.00 s) with their rate across the six late positions (1.25–2.50 s), CH rates were on average about 6 percentage points lower after late cues (late minus early, 95% CI −7.59 to −4.26, Holm-corrected P < .001, Figure 6B). However, participants had 4.75 s to respond after the earliest cue but only 2.5 s after the latest. To account for this difference, we repeated the analysis using only reports made within 2.5 s of each cue to see whether CH rates still declined with later cue positions. Over this interval, the decline in CH rate was smaller and no longer significant (Holm-corrected *P* = .167, Figure 6A). The mean difference between late and early cues likewise narrowed to 0.72 percentage points (95% CI −2.70 to 1.26, Holm-corrected *P* = .474, Figure 6B).

**Figure 6.**
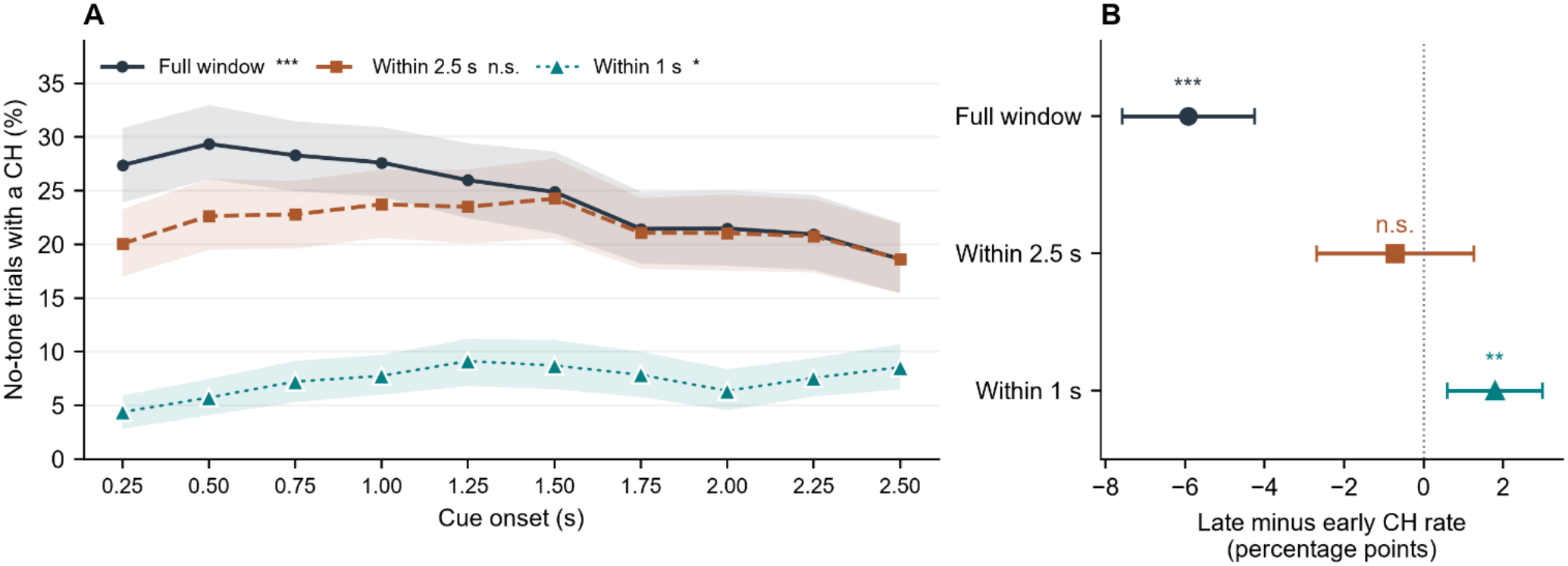
Effect of background exposure on hallucination rates (A) Mean CH rate across participants (N = 184) at each of the ten cue positions. At each cue position, CH rates were calculated as the percentage of no-tone trials on which a participant reported a tone within the specified window. The full window included all reports from cue onset to the trial deadline. The shorter windows included only reports made within 2.5 s or 1 s of the cue. Shading shows 95% bootstrap confidence intervals across participants. Stars in the legend indicate the significance of the linear trend across cue positions for each window. (B) Mean within-participant difference in CH rate between late cues (1.25–2.50 s after noise onset) and early cues (0.25–1.00 s). Negative values indicate a higher CH rate after early cues and positive values indicate a higher rate after late cues. Error bars show 95% confidence intervals. Stars indicate the significance of the late–early difference. P values were Holm-corrected across the three response windows within each panel. * P < .05, ** P < .01, *** P < .001, n.s. = nonsignificant.

Finally, we explored whether participants were more likely to respond promptly if they had waited longer by only counting reports made within 1 s of the cue. Participants reported a CH within 1 s on 4.4% of no-tone trials at the earliest cue and 8.6% at the latest (linear trend, Holm-corrected *P* = .019, Figure 6A). Across the grouped cue positions, prompt CHs were also more frequent after late cues than after early cues (mean difference +1.79 percentage points, 95% CI 0.59 to 2.98, Holm-corrected *P* = .007, Figure 6B).

Thus, when we compared the same 2.5 s after each cue, we found no clear evidence that participants were less likely to report a CH as the cue occurred later in the trial. They were, however, more likely to report a CH promptly after a later cue.

## Discussion

In the present study, we asked whether tone probability shapes detection when tone is present and category reports when no tone is present. We found that when a tone was present, participants reported the common category more often and classified common tones more accurately than rare tones, whereas on no-tone trials conditioned hallucinations (CHs) slightly favoured the rare category. Greater hallucination proneness was associated with more CHs overall, while the relationship between background exposure and CH rate depended on the response window.

### The difference between common-tone and rare tones

Although the two tone categories were equally probable in our experiment, the common tone was presented four times as often as any individual rare tones. Prior work showed that listeners more readily detect tones at frequently presented pitches, even when the task requires no pitch judgement.(7,16). Here we show that the advantage for a frequently presented tone extended to explicit tone categorisation. In our task, the 1,200- and 2,400-Hz tones switched roles across versions, allowing us to compare the same pitches when common and rare. We found that participants reported the same pitch more often when it was common, particularly at the lowest SNR when detectability was low. They were also more likely to classify common tones correctly when reported.

The preference for the common tone was also evident in participants’ mistakes. At every SNR, they more often mistook a rare tone for the common tone than the reverse. Luthra et al. (7) found that rare tones close in pitch to a frequently presented tone were easier to detect in noise. In our task, those nearby tones were the ones most often mistaken for the common tone, much as listeners in Samiee et al. (17) mistook a nearby pitch for a cueing tone they had just heard. Hearing one pitch more often may therefore help listeners detect neighbouring tones when they simply judge whether a tone is present, yet bias them towards reporting those neighbouring tones as common when they categorize what they heard. We further found that rare tones were more often mistaken for the common tone at the lowest SNR than at the highest, mostly because these errors persisted even at larger pitch distances. Lastly, errors declined with distance in both versions, but the decline was steeper when the rare tones were higher in pitch than the common tone. A related asymmetry has been seen in direct pitch comparisons, where listeners more often missed small changes to a higher pitch than equally small changes to a lower pitch. (18)

Given that the common category was favoured even at the lowest SNR, one might expect the same preference to be expressed in CHs. In a visual motion detection task, Chalk et al. (19) found that participants more readily detected motion in directions they had seen frequently and tended to report those same directions when they saw motion on trials where none was present. Our listeners showed a different pattern. When they reported hearing a tone on no-tone trials, they had a bias for the rare category, and this bias remained evident when we considered only high-confidence CHs. Thus, even a weak tone favoured a common-category report, whereas in noise alone the preference reversed.

### Hallucination proneness and the weighting of learned expectations

In our experiment, higher hallucination proneness was associated with higher CH rates, while detection thresholds did not differ between proneness groups. In Bayesian terms, a listener may rely more heavily on a prior because the prior itself is stronger or because the listener gives less weight to sensory evidence. Earlier CH studies have largely placed the difference in CH rates in the prior rather than the signal. In voice-hearers with and without psychosis, Powers et al. (3) found more CHs regardless of psychosis diagnosis; detection thresholds were disrupted only in the psychosis group that did not hallucinate, not in either hallucinating group - so the increase in CH rate tracked prior weighting rather than sensory sensitivity. Kafadar et al. (6), comparing people with and without hallucinations, likewise reported prior overweighting with no threshold difference. The exception is Benrimoh et al. (5), who, in a general-population sample, found reduced sensory precision - higher detection thresholds and lower confidence - in more hallucination-prone participants. Taken together, these findings are consistent with greater reliance on expectations. Whether reduced sensory sensitivity contributes to that reliance in the general population remains unclear. Benrimoh et al. (5) found elevated thresholds when participants listened for spoken pseudowords in white noise, whereas we found similar thresholds across proneness groups when participants listened for pure tones.

While CH rates may increase with hallucination proneness, we found no evidence that the high- and low-proneness groups differed in which tone category they reported on no-tone trials. This distinction raises a broader clinical question. When people hear voices, might what those voices say carry more clinical significance than the fact that they are heard at all? In the original CH task, Powers et al. (3) found that voice-hearers gave greater weight to prior expectations, including participants who heard voices daily without seeking treatment. Their findings suggest that the strong-priors account may help explain susceptibility to hallucinations across clinical and nonclinical groups. Further research comparing these groups have found that clinical voice-hearers tend to report more negative voice content than nonclinical voice-hearers.(20) While understanding how hallucinations arise is important in its own right, identifying what shapes their content in schizophrenia may help explain why some people find their voices distressing and disruptive while others hear voices without needing clinical support. This understanding could help clinicians focus support on the aspects of voice-hearing that cause each person the greatest difficulty.

### Background exposure and the timing of CH reports

Our second general question was whether forming a noise schema makes listeners less likely to mistake background noise for an expected tone. Hicks and McDermott (9) found that foreground detection improved over the first second of background exposure, so we predicted that CHs would likewise become less frequent with longer exposure. Although we saw no comparable improvement in tone detection, the decline in CH rates with later cues initially appeared to support this prediction. Earlier cues, however, left listeners more time to respond. When we accounted for this by only counting reports made within 2.5 s of each cue, we no longer found such a decline. In an exploratory analysis, shortening the window to 1 s reversed the pattern, with listeners more likely to report a CH after a later cue. This is consistent with prior research showing that when signal timing varies across trials, responses are often faster after a longer wait.(21) Our experiment therefore leaves open whether longer exposure to the background noise reduced the overall probability of a CH.

### Limitations

Our study had several limitations. The first concerns the difficulty of separating the effect of longer exposure to background noise from the effect of having less time to respond. Moving the cue later in the trial gave listeners more time to hear the background but less time to report a tone afterwards. Either feature could therefore explain why CH rates fell with later cues. Extending the trials would help clarify whether CH rates still fall as the cue is presented later or whether listeners simply reported more CHs after early cues because they had longer to respond.

Secondly, we drew on the same pool of 28 naturalistic background sounds during threshold estimation and the main task. Although each background noise was used once before any was repeated, listeners could already be familiar with a background when a new trial began.(9) A more direct test of the noise-schema prediction would use the same number of trials and the same post-cue response time at each cue position, while varying whether the background had been heard before.

Thirdly, the slight bias towards the rare tone category on no-tone trials may partly reflect how we defined the two categories. The rare category contained four pitches spread across a broad range, while the common category contained a single pitch. An ambiguous fluctuation in the background noise may therefore have been more likely to resemble a rare tone. A future version of the task could vary the pitch spacing between the rare tones while keeping their presentation probabilities constant to test whether the bias persists when the rare tones vary across different pitch ranges.

Lastly, engagement may have varied across participants. Some anecdotally reported they found the experiment interesting and wanted to perform well, while others described losing interest and finding it difficult to concentrate. The game-like features of our experiment may therefore have helped some participants stay focused more than others. It remains unclear to what extent these differences in engagement affected our findings.

## Future directions

Our findings suggest several directions for future research. One question this study leaves open is whether some sounds are more readily hallucinated in experimental settings. Pure tones allowed us to vary pitch precisely, but auditory hallucinations range from simple ringing to voices, music and animal sounds. (22) Powers et al. (3) used pure tones to elicit CHs, and Benrimoh et al. (5) adapted the task to use spoken pseudowords. Comparing these and other sounds in the same listeners would allow us to ask whether CHs are more frequent for some sound categories and whether that depends on hallucination proneness.

The context in which a sound is expected may also matter. For example, are CHs more or less frequent when the auditory background changes unpredictably than when it stays stable? Emotional context could also influence what listeners report. In an online general-population sample, Martin et al. (23) paired tones with images of spiders or flowers. When spider images served as cues, participants with greater fear of spiders tended to report more CHs early in the task, when the images reliably predicted a tone, and fewer later, as the association weakened. However, whether different cueing context elicit more CH in clinical cases remains unanswered.

If certain sounds or contexts consistently produce larger differences in CH rates between people with and without auditory hallucinations, they could make the CH paradigm a more sensitive test of hallucination susceptibility.(6) If these patterns also reflect what people experience outside the laboratory, they could help identify subgroups of people who hallucinate, both within schizophrenia and across other hallucinating populations, and guide our understanding of what each person hears and the circumstances in which it occurs.

## Conclusion

Overall, listeners were more likely to report the tone they encountered most often when a tone was present, whereas reports on no-tone trials showed a small bias towards the rare category. Higher hallucination-proneness scores were associated with more frequent CHs, with no evidence that proneness groups differed in which category they reported. Asking listeners which sound they heard as well as whether they heard one gives the CH paradigm a way to test whether the expectations that make a hallucination more likely also shape what it sounds like.

Hearing a sound frequently may shape both how readily we recognise it and which other sounds we judge to belong to the same category. Paradoxically, however, the same regularities that shape our perception of the external world may not govern what we perceive in the absence of sensory input.

## Notes

### Competing Interest Statement

The authors have declared no competing interest.

## REFERENCES

1. Hermann von Helmholtz. Helmholtz’s Treatise on Physiological Optics [Internet]. Vol. 3. New York, NY: Dover Publications, Inc.; 1962 [cited 2026 Jul 23]. 734 p. Available from: http://archive.org/details/helmholtzstreati0003jame

2. Ramachandran VS. Perception of shape from shading. Nature. 1988 Jan;331(6152):163–6. doi:10.1038/331163a0

3. Powers AR, Mathys C, Corlett PR. Pavlovian conditioning-induced hallucinations result from overweighting of perceptual priors. Science. 2017 Aug 11;357(6351):596–600. doi:10.1126/science.aan3458 PubMed PMID: 28798131; PubMed Central PMCID: PMC5802347.

4. Friston KJ. Hallucinations and perceptual inference. Behavioral and Brain Sciences. 2005 Dec;28(6):764–6. doi:10.1017/S0140525X05290131

5. Benrimoh D, Fisher VL, Seabury R, Sibarium E, Mourgues C, Chen D, et al. Evidence for Reduced Sensory Precision and Increased Reliance on Priors in Hallucination-Prone Individuals in a General Population Sample. Schizophr Bull. 2024 Mar 1;50(2):349–62. doi:10.1093/schbul/sbad136

6. Kafadar E, Fisher VL, Quagan B, Hammer A, Jaeger H, Mourgues C, et al. Conditioned Hallucinations and Prior Overweighting Are State-Sensitive Markers of Hallucination Susceptibility. Biological Psychiatry. 2022 Nov 15;Cortical Mechanisms of Psychosis 92(10):772–80. doi:10.1016/j.biopsych.2022.05.007

7. Luthra S, Luor A, Tierney AT, Dick F, Holt LL. Statistical learning dynamically shapes auditory perception. npj Sci Learn. 2025 Jun 19;10(1):41. doi:10.1038/s41539-025-00328-z

8. McDermott JH, Simoncelli EP. Sound Texture Perception via Statistics of the Auditory Periphery: Evidence from Sound Synthesis. Neuron. 2011 Sep 8;71(5):926–40. doi:10.1016/j.neuron.2011.06.032 PubMed PMID: 21903084.

9. Hicks JM, McDermott JH. Noise schemas aid hearing in noise. Proceedings of the National Academy of Sciences. 2024 Nov 19;121(47):e2408995121. doi:10.1073/pnas.2408995121

10. Woods KJP, Siegel MH, Traer J, McDermott JH. Headphone screening to facilitate web-based auditory experiments. Atten Percept Psychophys. 2017 Oct;79(7):2064–72. doi:10.3758/s13414-017-1361-2 PubMed PMID: 28695541; PubMed Central PMCID: PMC5693749.

11. Siddi S, Ochoa S, Laroi F, Cella M, Raballo A, Saldivia S, et al. A Cross-National Investigation of Hallucination-Like Experiences in 10 Countries: The E-CLECTIC Study. Schizophr Bull. 2019 Jan 1;45(Supplement_1):S43–55. doi:10.1093/schbul/sby156

12. Aleman A, Nieuwenstein MR, Böcker KB, de Haan EH. Temporal stability of the Launay-Slade Hallucination Scale for high- and low-scoring normal subjects. Psychol Rep. 1999 Dec;85(3 Pt 2):1101–4. doi:10.2466/pr0.1999.85.3f.1101 PubMed PMID: 10710963.

13. Morrison AP, Wells A, Nothard S. Cognitive factors in predisposition to auditory and visual hallucinations. British Journal of Clinical Psychology. 2000;39(1):67–78. doi:10.1348/014466500163112

14. Watson AB, Pelli DG. Quest: A Bayesian adaptive psychometric method. Perception & Psychophysics. 1983 Mar 1;33(2):113–20. doi:10.3758/BF03202828

15. Hamari J, Koivisto J, Sarsa H. Does Gamification Work? – A Literature Review of Empirical Studies on Gamification. In: 2014 47th Hawaii International Conference on System Sciences [Internet]. 2014 [cited 2026 Jul 24]. p. 3025–34. Available from: https://ieeexplore.ieee.org/document/6758978 doi:10.1109/HICSS.2014.377

16. Greenberg GZ, Larkin WD. Frequency-response characteristic of auditory observers detecting signals of a single frequency in noise: the probe-signal method. J Acoust Soc Am. 1968 Dec;44(6):1513–23. doi:10.1121/1.1911290 PubMed PMID: 5702025.

17. Samiee S, Vuvan D, Florin E, Albouy P, Peretz I, Baillet S. Cross-Frequency Brain Network Dynamics Support Pitch Change Detection. J Neurosci. 2022 May 4;42(18):3823–35. doi:10.1523/JNEUROSCI.0630-21.2022 PubMed PMID: 35351829; PubMed Central PMCID: PMC9087716.

18. Giuliano RJ, Pfordresher PQ, Stanley EM, Narayana S, Wicha NYY. Native experience with a tone language enhances pitch discrimination and the timing of neural responses to pitch change. Front Psychol. 2011;2:146. doi:10.3389/fpsyg.2011.00146 PubMed PMID: 21886629; PubMed Central PMCID: PMC3155092.

19. Rapidly learned stimulus expectations alter perception of motion | JOV | ARVO Journals [Internet]. [cited 2026 Nov 29]. Available from: https://jov.arvojournals.org/article.aspx?articleid=2191633

20. Baumeister D, Sedgwick O, Howes O, Peters E. Auditory verbal hallucinations and continuum models of psychosis: A systematic review of the healthy voice-hearer literature. Clinical Psychology Review. 2017 Feb 1;51:125–41. doi:10.1016/j.cpr.2016.10.010

21. Human response times are governed by dual anticipatory processes with distinct neural signatures | Communications Biology [Internet]. [cited 2026 Dec 4]. Available from: https://www.nature.com/articles/s42003-025-07516-y

22. McCarthy-Jones S, Trauer T, Mackinnon A, Sims E, Thomas N, Copolov DL. A New Phenomenological Survey of Auditory Hallucinations: Evidence for Subtypes and Implications for Theory and Practice. Schizophr Bull. 2014 Jan;40(1):231–5. doi:10.1093/schbul/sbs156 PubMed PMID: 23267192; PubMed Central PMCID: PMC3885292.

23. Martin JM, Fisher VL, Eckert AL, Powers A, Sterzer P. Individual threat-relevance accelerates belief-updating in conditioned hallucinations. Sci Rep. 2026 Jun 13;16(1):19557. doi:10.1038/s41598-026-52299-9

