## Supplementary for "Tone probability and the content of conditioned hallucinations"

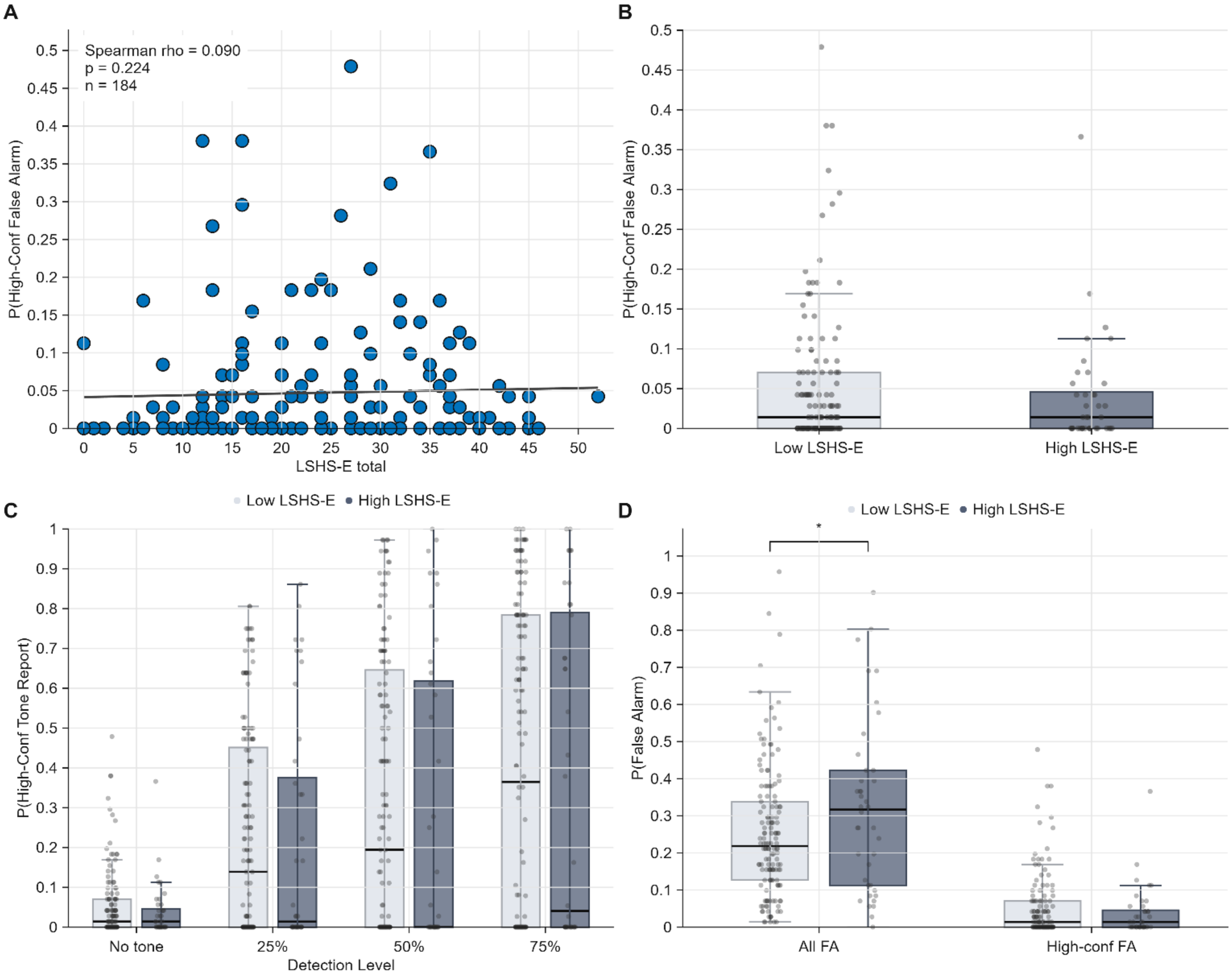



***Fig. A1.*** *CHs restricted to high-confidence reports. Confidence was recorded as a continuous 1–5 hold-to-fill measure; reports with confidence $\geq 3$ were classified as high-confidence.* ***(A)*** *LSHS-E score plotted against high-confidence CH rate for all participants; the positive association was no longer significant (Spearman's rho = .09, $P = .224$, $n = 184$).* ***(B)*** *High-confidence CH rate did not differ significantly between groups (Mann–Whitney $U = 2829$, $P = .857$, Cliff's $\delta = -0.02$).* ***(C)*** *Proportion of trials receiving a high-confidence tone report on no-tone trials and at the 25%, 50% and 75% detection levels; groups did not differ significantly at any level (all $P \geq .573$, with Holm–Bonferroni correction across the three tone-present levels).* ***(D)*** *False-alarm rate by group under both definitions side by side*

*– all CHs, and high-confidence CHs only. The group difference was significant for the full set (one-sided $P = .046$, Cliff's $\delta = 0.17$) but not when reports were restricted by confidence (two-sided $P = .857$). Many participants produced no high-confidence CHs at all, so both high-confidence distributions sit close to the floor. Boxes show the median and interquartile range with individual participants overlaid; *$P < .05$. Note: LSHS-E, Launay-Slade Hallucination Scale – Extended; CH, conditioned hallucination.*

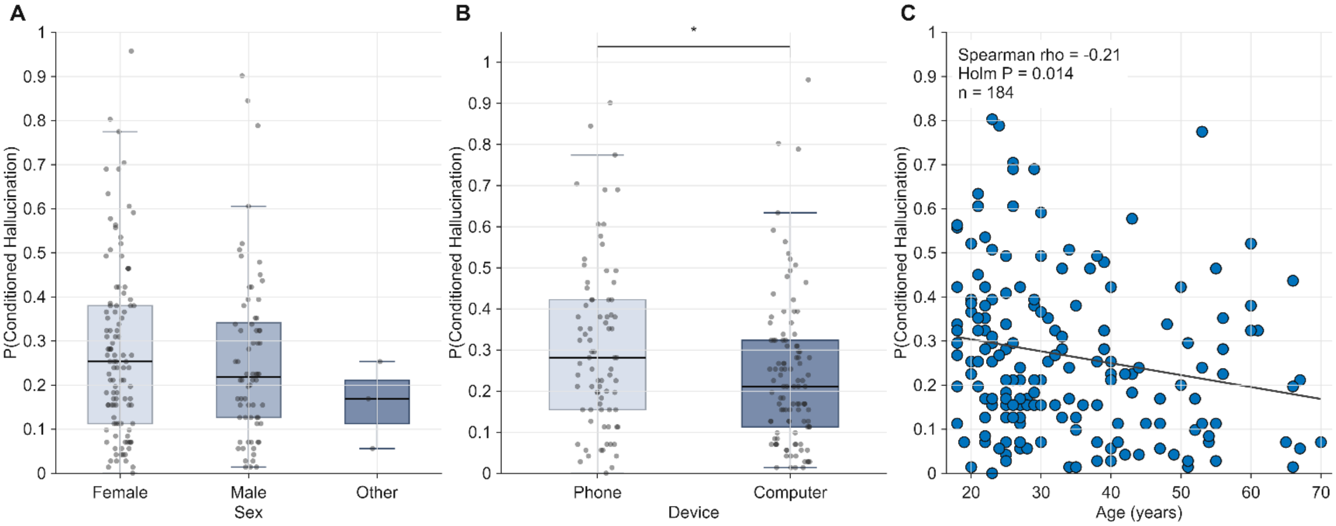


Fig. A2. *CH rate by participant characteristics. CH rate is compared across **(A)** sex (female $n = 109$, male $n = 68$, other $n = 3$), **(B)** testing device (phone $n = 79$, computer $n = 105$), and **(C)** age, plotted continuously ($n = 184$). Both testing device and age were significantly associated with CH rate after Holm–Bonferroni correction across the three tests: sex (Kruskal–Wallis $H(2) = 1.48$, $P = .478$), device (Mann–Whitney $U = 5026.5$, raw $P = .014$, Holm-corrected $P = .028$, Cliff's $\delta = 0.21$), and age (Spearman's rho $= -.21$, Holm-corrected $P = .014$). Boxes show the median and interquartile range with individual participants overlaid. Note: CH, conditioned hallucination.*

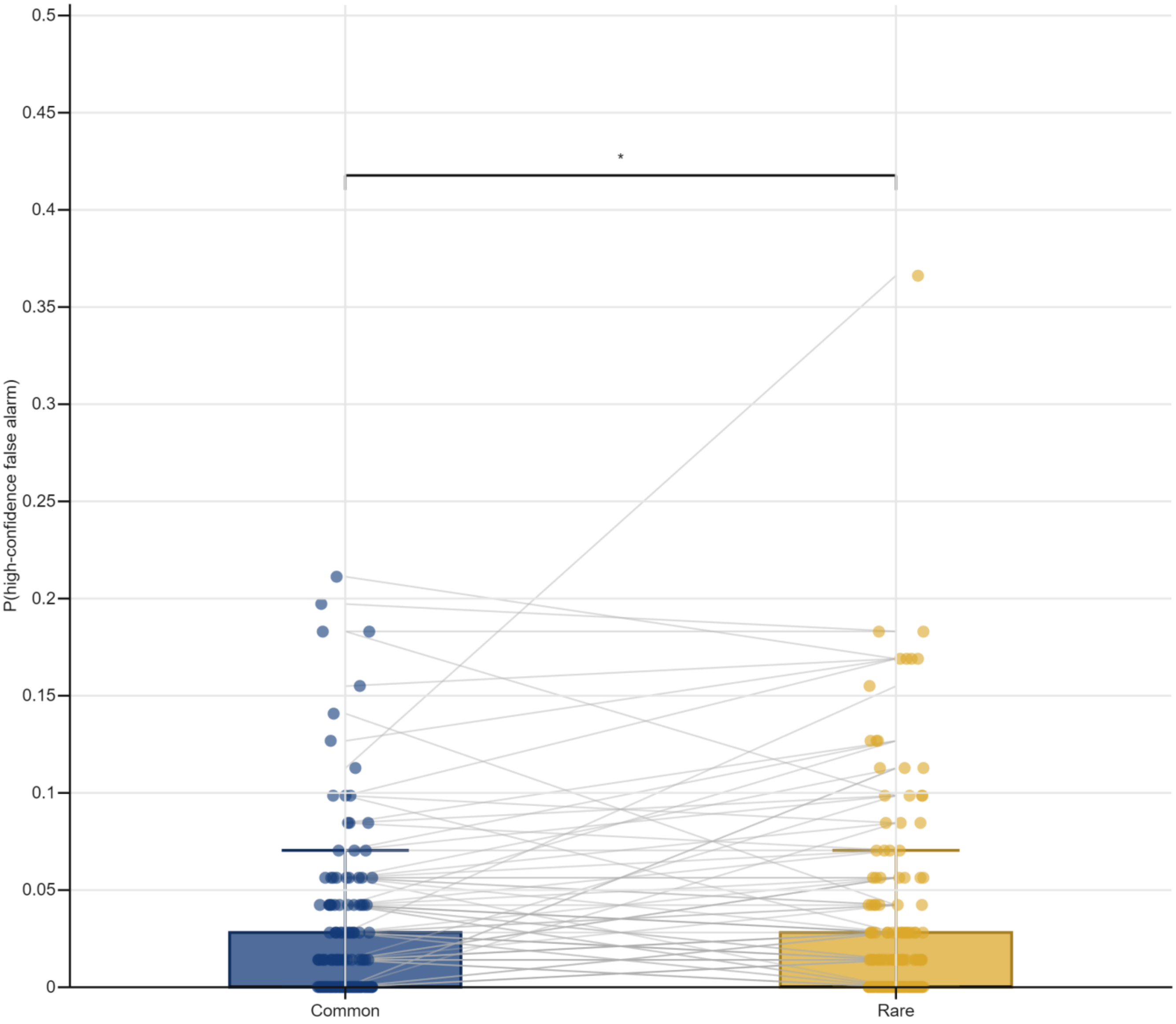


**Fig. A3.** *Common- and rare-category CHs restricted to high-confidence reports. Common- and rare-category reports on no-tone trials are compared within participants, including only reports made with confidence $\geq 3$. The rare-category bias observed across all CHs was preserved: rare-category reports remained more frequent than common-category ones (both medians = 0% [IQR 0–2.8]; Wilcoxon signed-rank $W = 1173.5$, rank-biserial $r = -0.29$, $P = .021$). Note:CH, conditioned hallucination.*

### Category errors in common and rare tones

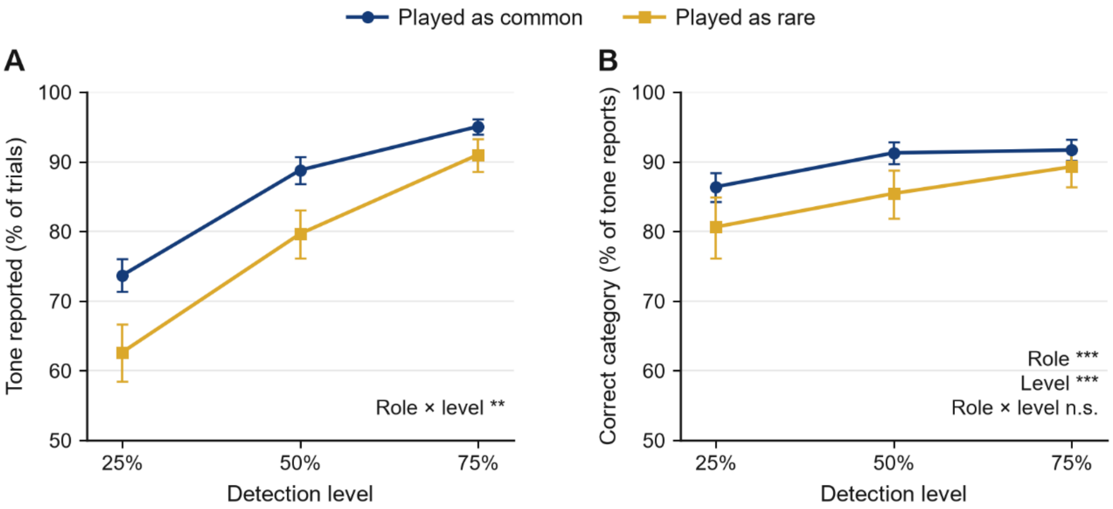


**Fig. A4.**

We asked whether the tendency to mistake rare tones for the common tone was stronger in either LSHS-E group. Among trials on which participants reported a tone, both groups more often mistook a rare tone for the common tone than the reverse. Averaged across the three detection levels, the difference between the two error rates was 8.0 percentage points in the low group ($n = 144$) and 7.6 percentage points in the high group ($n = 40$). The size of this bias did not differ significantly between groups, nor did its linear trend across detection levels (both Holm-corrected $P = 1.00$).

We next explored whether pitch distance affected these errors differently in the two groups. In both groups, participants were less likely to mistake a rare tone for the common tone as the two pitches grew further apart. For every three semitones of separation, the estimated odds of this error fell by 31% in the low group and 33% in the high group. The decline did not differ significantly between groups (pitch distance × group, Holm-corrected $P = 1.00$). We also found no evidence that the group difference in this decline varied with detection level or with whether the rare tones were higher or lower in pitch than the common tone (Holm-corrected $P = .403$ and $P = 1.00$, respectively).

### Tone detection during exposure to background noise

Hicks and McDermott (2024) asked listeners to judge whether a sound clip contained one or two sources. In our task, a visual cue indicated when to listen for a tone, and participants reported which tone category they heard. To examine whether detection improved during the first second of background exposure, we first followed their scoring approach. For each participant, we estimated detection sensitivity ($d'$) at each cue position using the hit rate at that position and a single false-alarm rate pooled across no-tone trials. Sensitivity showed no linear trend across the four cues presented during the first second (0.25, 0.50, 0.75 and 1.00 s, mean slope = $-0.001$ $d'$/s, 95% CI $[-0.073, 0.072]$). Across all ten cue positions, sensitivity declined (mean slope = $-0.125$ $d'$/s, 95% CI $[-0.143, -0.107]$).

Because our visual cue was also presented on no-tone trials, we could estimate sensitivity using hits and false alarms from the same cue position. We also accounted for the unequal number of trials across positions by matching trial counts within each participant and detection level, and counted only reports made within 2.5 s of the cue. Under this scoring approach, sensitivity declined slightly across the first four cue positions (slope = $-0.11$ $d'$/s, 95% CI $[-0.20, -0.01]$) and increased slightly across all ten (slope = $0.04$ $d'$/s, 95% CI $[0.01, 0.08]$, both Holm-corrected $P = .033$). The trend across the full trial therefore depended on how sensitivity was estimated. Neither analysis showed the improvement in detection during the first second of background exposure that Hicks and McDermott observed.
